# The contribution of human DNMT1 N-terminal regulatory domains to DNA binding and catalysis

**DOI:** 10.64898/2026.11.30.770297

**Authors:** Ella R. Tommer, Linnea Jansson-Fritzberg, Thomas R. Cech

## Abstract

Methylation of DNA at CpG dinucleotides is an epigenetic regulatory mark that typically suppresses transcription of the downstream gene, providing the flexibility to turn on and off gene expression to differentiate cell types or respond to stimuli. Dysregulation of the DNA methylation landscape is implicated in diverse disease pathologies, including many cancers. DNA methyltransferase 1 (DNMT1) is the main maintenance methyltransferase in mammals, copying parent strand methylation patterns onto daughter strands following DNA replication. Here, we use protein deletions and *in vitro* enzyme assays to test the function of N-terminal regulatory domains of human DNMT1 and find that the intrinsically disordered region (IDR) and Replication Foci Targeting Sequence (RFTS) contribute to DNA binding and methylation activity. The number and spacing of adjacent hemi-methylated CpG sites on substrate DNA have a modest effect on activity within a two-fold range. The DNMT1 RFTS domain contribution to DNA binding and activity is consistent with an autoinhibitory function, engagement with DNA, and possible facilitation of processivity.

## Introduction

DNA methylation, in combination with other epigenetic modifications, establishes transcriptional programs that differentiate cell fates and silence transposable DNA elements. Maintenance of DNA methylation patterns ensures proper cell functioning and identity(1, 2). Following DNA replication, the methylated parent DNA strand is base-paired with an unmethylated daughter strand. This hemi-methylated DNA must be converted to fully methylated DNA to maintain epigenetic patterns. Given its strong preference for hemi-methylated DNA (3), DNA methyltransferase 1 (DNMT1) recapitulates the DNA methylation pattern of the parent strand onto the daughter strand after DNA replication and additionally has some *de novo* methylation activity on transposable element loci(4, 5). DNMT1 disruption prevents stem cell differentiation and is embryonic lethal(6–8). DNA hypomethylation and/or hypermethylation of select loci is a hallmark of many cancers. DNMT1 inhibitors are currently used as therapeutics for cancers including acute myeloid leukemia, chronic myelomonocytic leukemia and myelodysplastic syndrome and are under investigation for treatment of breast, colon, and prostate cancers(2, 9–12). Hence, DNMT1 is crucial for cellular health and identity.

Human DNMT1 is a large protein (1616 amino acids, 183 kDa) comprised of N-terminal regulatory domains and a C-terminal catalytic (CAT) domain. The RFTS domain is of particular interest because mutations therein cause Autosomal Dominant Cerebellar Ataxia, Deafness, and Narcolepsy (ADCA-DN) and Hereditary Sensory and Autonomic Neuropathy Type 1E (HSAN1E)(13, 14). The first 351 amino acids, thought to be an IDR, contain an allosteric activator domain activated by 5-methyl-cytosine-containing DNA in a zinc-dependent fashion(15, 16). The CXXC domain (amino acids 621-698) contributes to specificity for hemi-methylated CpG sites(17, 18) in the context of initial substrate binding but not when DNMT1 processively methylates successive sites(3). Various studies have outlined a role for both N-terminal regulatory domains and the catalytic domain in hemi-methylated DNA specificity (3, 17, 19, 20). In a cellular context, various protein interacting partners target DNMT1 to appropriate genomic loci and increase its methylation rate, processivity, and/or accuracy following replication(21–25). A number of these interacting proteins bind the IDR and RFTS domains of DNMT1(21, 23–25). This N-terminal region of human DNMT1 may also contain nuclear localization sequences, given their location in mouse DNMT1(26).

Given the unique and critical activity of DNMT1, multiple biochemical studies have elucidated kinetic and mechanistic details of its function. DNMT1 methylates DNA processively(27–30). Furthermore, DNMT1 activity has been purported to be regulated by autoinhibition. In particular, structural and biochemical studies have demonstrated a basis for autoinhibition by the CXXC(31) and RFTS(32–34) domains, although later studies showed a limited role for CXXC autoinhibition when comparing full-length DNMT1 to truncations lacking the CXXC and to structure-informed point mutants(20, 35). Methylated DNA binding has been shown to allosterically activate DNMT1 by relieving autoinhibitory contacts (in combination with other interacting proteins, such as histone H3)(16, 33).

Given the evidence for complex regulation of DNMT1 activity and specificity, this work aims to further explore the role of the N-terminal regulatory domains including the IDR and RFTS domains, specifically in the context of DNMT1’s active conformation as it processively methylates hemi-methylated DNA. In this study, we compare domain truncations to full-length (FL) human DNMT1 to further interrogate the contributions of the N-terminal domains to enzymatic activity.

## Results

### Hemi-methylated DNA substrates and DNMT1 truncations

A series of hemi-methylated duplex DNA substrates (Figs. 1*A* and S1) was designed to test the effect of the density of CpG sites on enzyme activity; each hemi-methylated CpG was surrounded by flanking sequences reported to enhance DNMT1 activity(36). Full-length (FL) and N-terminal truncations of DNMT1 were expressed in baculovirus-infected insect cells and purified using ion-exchange and size-exclusion chromatography (Figs. 1*B* and S2*A*). The SEC elution profiles provided an initial indication that the truncated proteins were well folded (Fig. S3).

**Figure 1:**
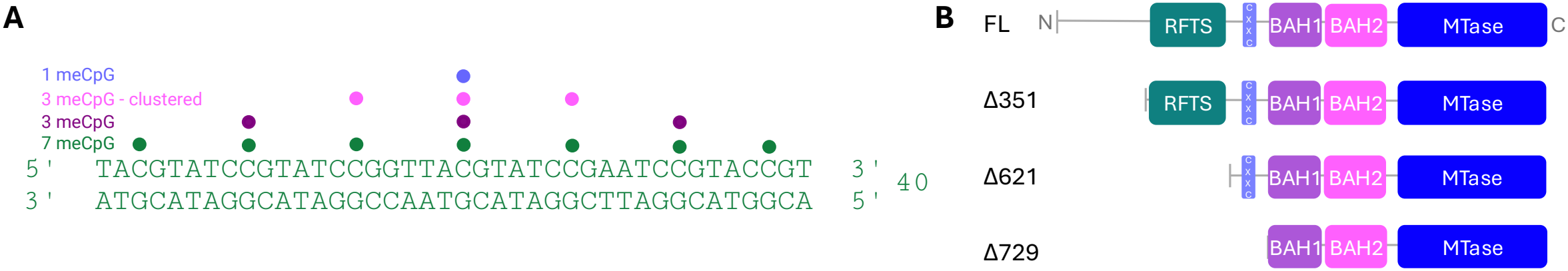
Methylation assay reactants. **A**, Synthesized hemi-methylated DNA oligos used in reactions. 5-methyl-cytosines are labeled with a dot and oligo names are shown on the upper left. Oligos had the same sequence with differing hemi-methylation patterns. **B**, Domain map of human DNMT1 constructs used in reactions. Construct name is shown on the left. FL (residues 1-1616), Δ351 (residues 351-1616), and Δ621 (residues 621-1616) were used in activity assays. These constructs and Δ729 (residues 729-1616) were used in binding experiments.

### Binding of DNMT1 domain truncations to hemi-methylated DNA and pUG-fold RNA

Binding of hemi-methylated DNA was measured for FL DNMT1 and various N-terminal truncations using EMSA (electrophoretic mobility shift assay). The 40-bp DNA approximates the size of a nucleosome linker and contains 7 hemi-methylated CpG sites. Based on the affinities of these truncated proteins, the IDR, RFTS domain, and CXXC domains all contribute to hemi-methylated DNA binding (Fig. 2*A* and Table 1). DNA binding was highly cooperative for all proteins (Hill coefficient ∼2 – 3), suggesting that the binding of one protein to the DNA facilitates the binding of additional protein(s) (Fig. 2*A* and Table 1).

**Table 1:**
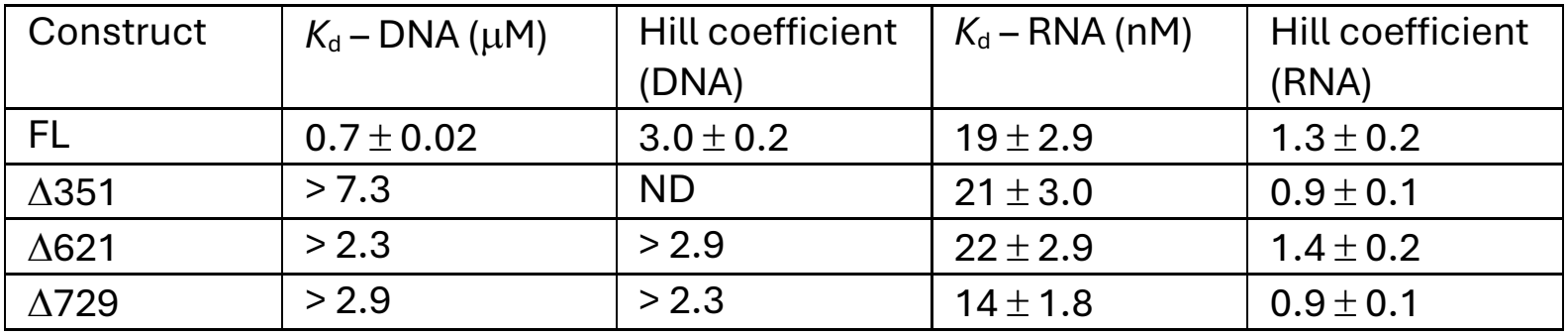
DNA binding is cooperative and dependent on N-terminal domains, RNA binding is not cooperative and not dependent on N-terminal domains. Hill coefficients and apparent *K*_d_ of binding for FL DNMT1 and Δ351, Δ621, and Δ729 truncations determined from electromobility gel shift curve fits (*figure 2*). ND, not determined because of incomplete binding.

| Construct | *K*<sub>d</sub> – DNA (μM) | Hill coefficient (DNA) | *K*<sub>d</sub> – RNA (nM) | Hill coefficient (RNA) |
|---|---|---|---|---|
| FL | 0.7 ± 0.02 | 3.0 ± 0.2 | 19 ± 2.9 | 1.3 ± 0.2 |
| Δ351 | > 7.3 | ND | 21 ± 3.0 | 0.9 ± 0.1 |
| Δ621 | > 2.3 | > 2.9 | 22 ± 2.9 | 1.4 ± 0.2 |
| Δ729 | > 2.9 | > 2.3 | 14 ± 1.8 | 0.9 ± 0.1 |

**Figure 2:**
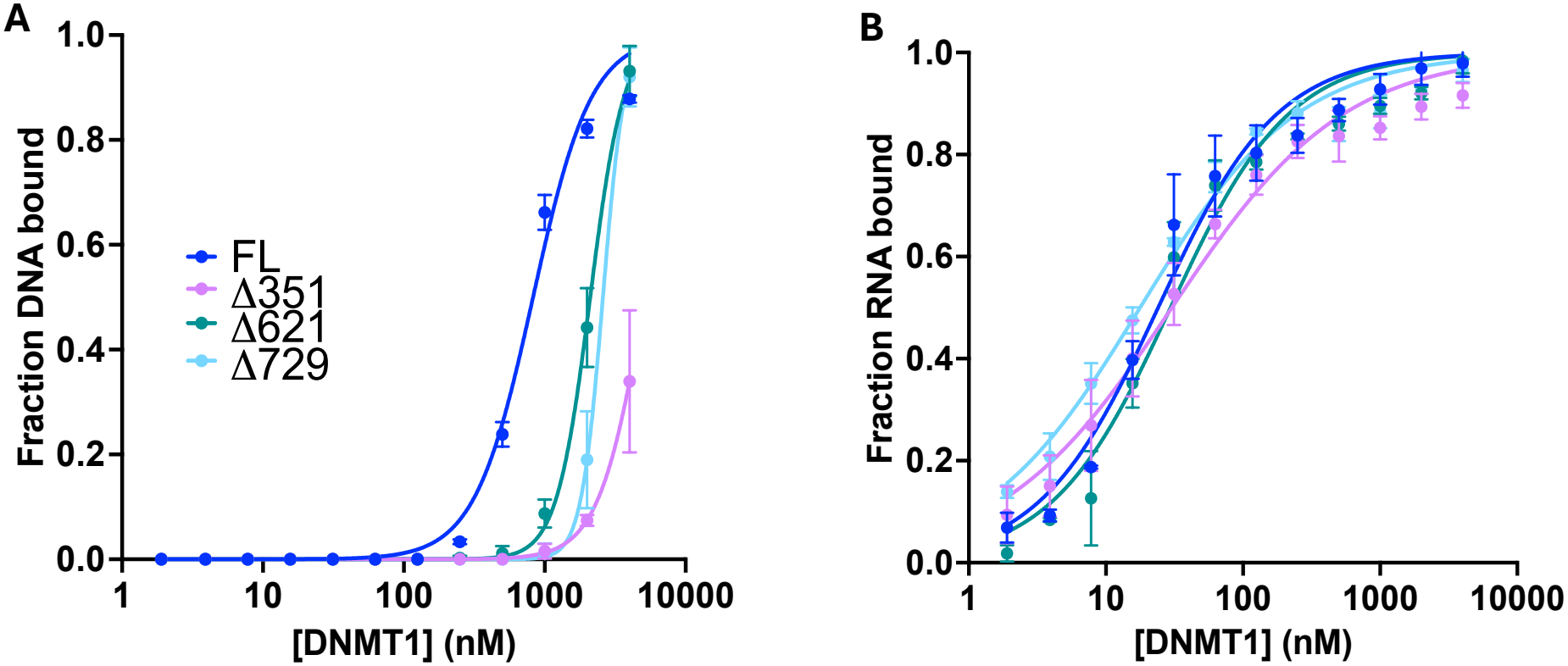
N-terminal regulatory domains important for binding hemi-methylated DNA but dispensable for binding (GU)_20_ RNA. **A**, Fraction of 7 meCpG DNA bound at varied [protein] for FL DNMT1 and N-terminal truncations (measured by electromobility gel shift, error bars represent +/- SEM of 3 replicate gels each). **B**, Fraction of (GU)_20_ RNA bound at varied [protein] for FL DNMT1 and N-terminal truncations (measured by electromobility gel shift, error bars represent +/- SEM of 3 replicate gels each).

RNA has been shown to inhibit DNA methylation in cells(37), and RNAs containing 12 or more GU repeats, which fold into a non-canonical G-quadruplex structure called a pUG-fold(38), bind with particularly high affinity to DNMT1 and inhibit its activity *in vitro*(39). We found that (GU)_20_ RNA binding, which occurred with > 10-fold higher affinity than DNA binding, was independent of truncated N-terminal domains (Fig. 2*B* and Table 1). These data suggest that RNA binds to the C-terminal half of DNMT1, and that the minimal RNA-binding domain was intact in all N-terminal truncations. RNA binding was non-cooperative (Hill coefficient ∼1), suggesting a one-to-one complex of protein with this compact pUG-fold RNA (Fig. 2*B* and Table 1).

### Activity of N-terminal DNMT1 domain truncations

DNMT1 was reacted with hemi-methylated DNA and ^3^H-SAM, and ^3^H incorporation into DNA was used as a readout of methylation activity. Initial reaction rates were proportional to the concentration of DNMT1 as expected (Fig. S4). Unmethylated DNA substrate controls showed only background levels of incorporation, as expected (Fig. S5). Previous *in vitro* work with DNMT1 has been done with no added salt in reaction buffers(28, 29, 32, 40–42). We hypothesized that the lack of DNA charge neutralization by physiological salts could affect DNMT1’s ability to engage DNA and/or to methylate DNA processively. We therefore tested reaction conditions closer to physiological cellular conditions. Addition of 100 mM KCl to the reaction decreased apparent DNMT1 activity ∼5-fold (Fig. S6). We therefore performed all subsequent activity assays with 100 mM KCl to better approximate physiological conditions.

We measured the activity of the truncated forms of DNMT1 in the linear phase of the reaction (within the first 30 minutes). When the DNA substrate was present at 2.25 µM, which is sub-saturating for the truncated mutants (Fig. 2*A* and Table 1), we expected that they would exhibit reduced activity relative to FL DNMT1. Indeed, FL DNMT1 was more active than Δ351 and Δ621 truncations on a variety of hemi-methylated substrates under these conditions (Fig. 3). The Δ621 truncation also trended towards being more active than the Δ351 truncation (Fig. 3). While Δ621 activity on the 1 meCpG substrate was less consistent among multiple independent experiments compared to other substrates, the difference between FL and Δ621 activity was smallest on this substrate (Fig. 3*A*).

**Figure 3:**
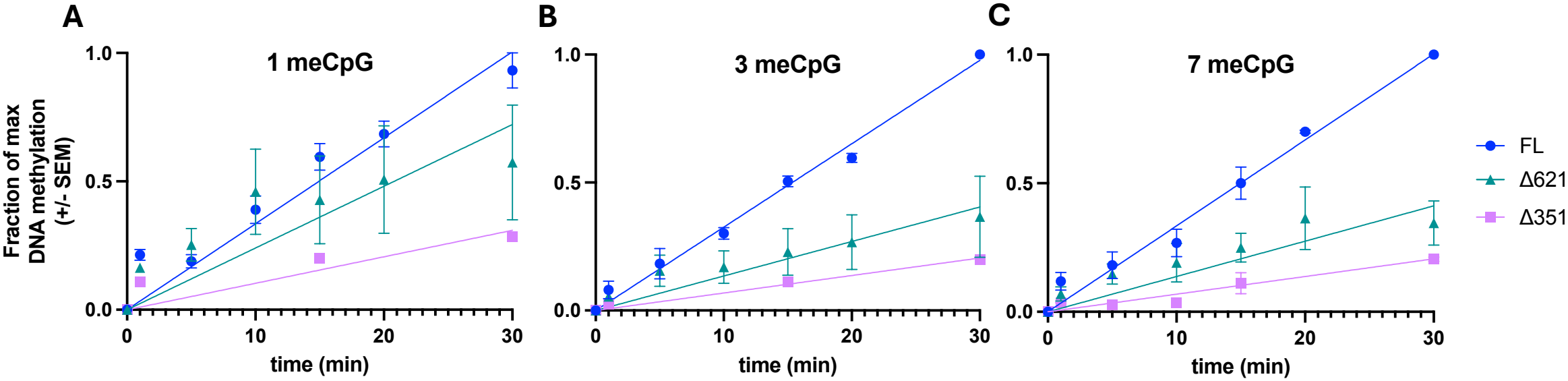
Activity of FL DNMT1 is greater than Δ351 and Δ621 truncations. **A-C**, Results of radioactive methylation activity assay normalized to maximum value obtained within each comparison. 250 nM protein was reacted with 2.25 µM DNA. Error bars represent +/- SEM of averaged duplicate reactions (N=2 comparisons of FL, Δ621, and Δ351 at t=1,15,30 min; N=6 comparisons of FL and Δ621at t=1,5,10,15,20,30 min). Statistical significance (see below) was calculated with analysis of covariance (ANCOVA). **A**, Activity of FL DNMT1 and truncations on 1 meCpG substrate. Slope of FL activity was significantly different than Δ621 (P=0.0420) and Δ351 (P=0.0002). **B**, Activity of FL DNMT1 and truncations on 3 meCpG substrate. Slope of FL activity was significantly different than Δ621 (P<0.0001) and Δ351 (P<0.0001). **C**, Activity of FL DNMT1 and truncations on 7 meCpG substrate. Slope of FL activity was significantly different than Δ621 (P<0.0001) and Δ351 (P<0.0001).

To directly compare FL and truncated DNMT1 turnover rates, we assayed DNMT1 activity at saturating [DNA]. Based on *K*_d_ values (Fig. 2*A* and Table 1), we hypothesized that 22.5 µM DNA would be saturating for all three protein constructs. Comparison of activity assays with 11.25 and 22.5 µM DNA showed little change in rate, indicating that the conditions were indeed saturating for DNA (Fig. S7). Comparison of FL and truncations at 22.5 µM DNA showed that Δ621 was more active than FL and the Δ351 truncation on both 1 meCpG and 7 meCpG substrates (Fig. 4) in agreement with previous reports of DNMT1 RFTS domain autoinhibition(31, 32). The difference between Δ621 and FL/Δ351 activity was greatest on the 1 meCpG substrate (Fig. 4*A* and Table 2), suggesting that RFTS autoinhibition decreases *k*_*cat*_ more for the one-site substrate than for substrates with multiple successive sites. Indeed, quantitative comparison of FL versus Δ621 rates showed Δ621 was ∼2.2-fold more active than FL on the 1 meCpG substrate, but only ∼1.7-fold more active than FL on the 7 meCpG substrate (Table 2). The equal activity of FL and Δ351 indicates that the IDR has no effect on activity if the DNA substrate is saturating.

**Table 2:**
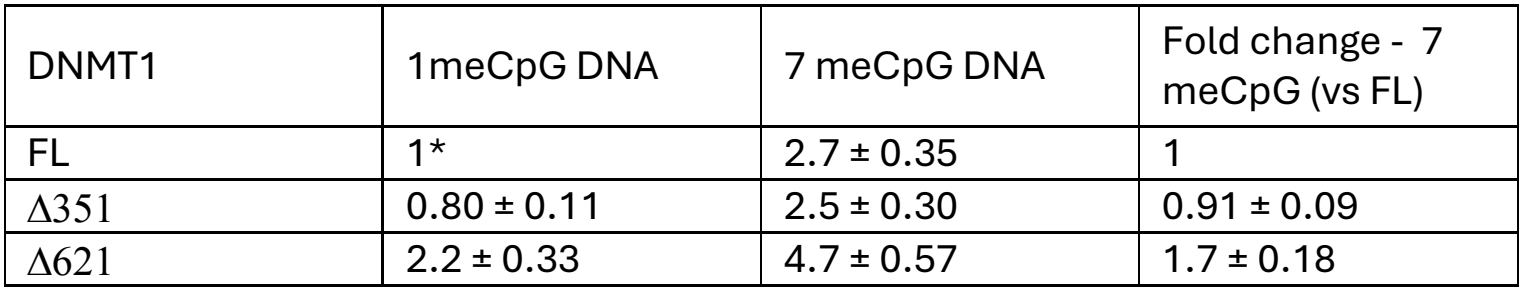
Difference between Δ621 and FL initial rate is greatest on the 1 meCpG substrate. Relative rates were calculated from cpm/min linear regression of N = 3 replicates per condition with each replicate containing duplicate reactions. Error was propagated from the standard error of the regression slope. *Normalized value of 1 corresponds to *k*_cat_ ^app^ = 0.54 ± 0.05 h^-1^ assuming 10% ^3^H detector counting efficiency (which could not be empirically determined due to ^3^H incorporation into a nucleic acid quenching liquid scintillation counting to an unknown extent), These *k*_cat_ ^app^ values are lower than some reported in the literature which may reflect the inclusion of 100 mM KCl in our buffer conditions (figure *S7*) and the sub-saturating [SAM] in our assay.

**Figure 4:**
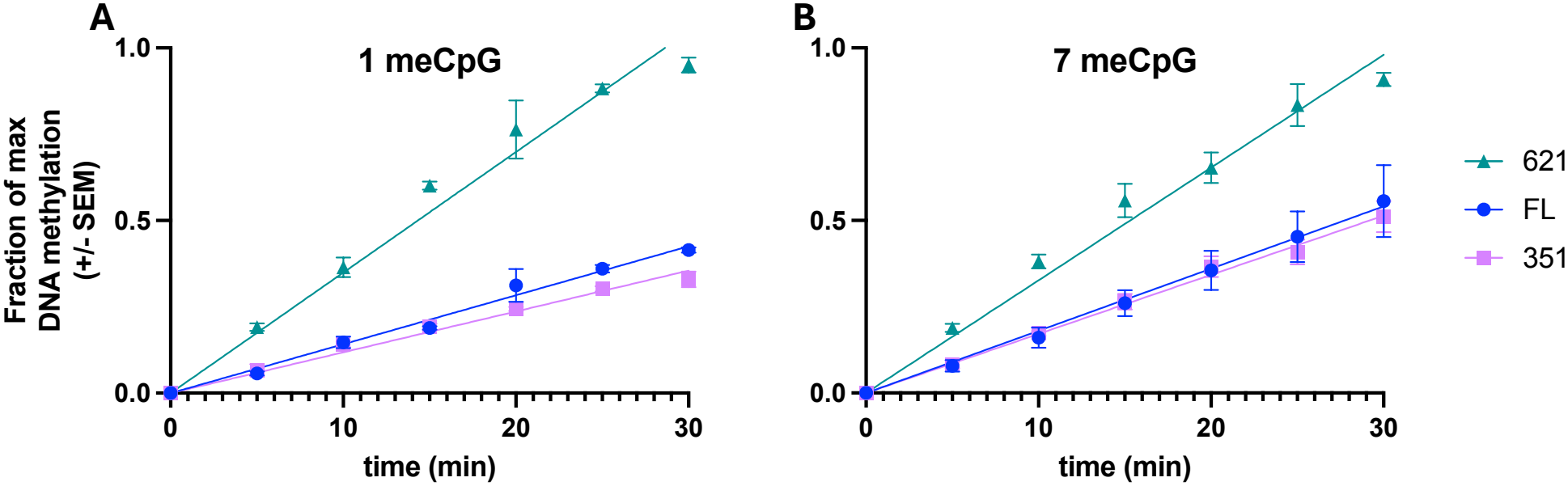
*k*_cat_^app^ of Δ621 DNMT1 is greater than FL and Δ351. **A-B**, Results of radioactive methylation activity assay normalized to maximum value within each comparison. 250 nM protein was reacted with 22.5 µM DNA. Error bars represent +/- SEM of averaged duplicate reactions (N=3 comparisons of FL, Δ621, and Δ351 at t=5,10,15, 20, 25, and 30 mins). Statistical significance (see below) was calculated with analysis of covariance (ANCOVA). **A**, Activity of FL DNMT1 and truncations on 1 meCpG substrate. Slope of Δ621 activity was significantly different than FL (P<0.0001) and Δ351 (P<0.0001). **B**, Activity of FL DNMT1and truncations on 7 meCpG substrate. Slope of Δ621 activity was significantly different than FL (P=0.0039) and Δ351 (P<0.0001).

### Effect of substrate meCpG density and spacing

We next compared the activity of each protein construct on various hemi-methylated substrates to reveal hemi-methylation pattern preferences (Fig. 5). Because oligos were equimolar in the reaction, reactions with the 7 meCpG substrate had 7 times the available hemi-methylated CpG sites than the 1 meCpG substrate. Therefore, we expected activity to scale with the number of hemi-methylated CpG sites, with 7 meCpG being the most active. Instead, for FL DNMT1 we observed an equivalent methylation rate for 7 meCpG and 3 meCpG, and 7 meCpG DNA methylation occurred at a rate only 1.5-2-fold greater than 1 meCpG instead of the predicted 7-times (Fig. 5*A*). One possible explanation was that the substrates with closely spaced meCpG sites might be disfavored. This was tested by comparing 3 meCpG with 3 meCpG - clustered (see Fig. 1*A*), but in this case the clustered substrate showed higher reactivity (Fig. 5, *D* and *E*), contrary to the hypothesis. We conclude that the number and spacing of meCpG sites affects DNMT1 reaction rates by as much as two-fold, with little predictability.

**Figure 5:**
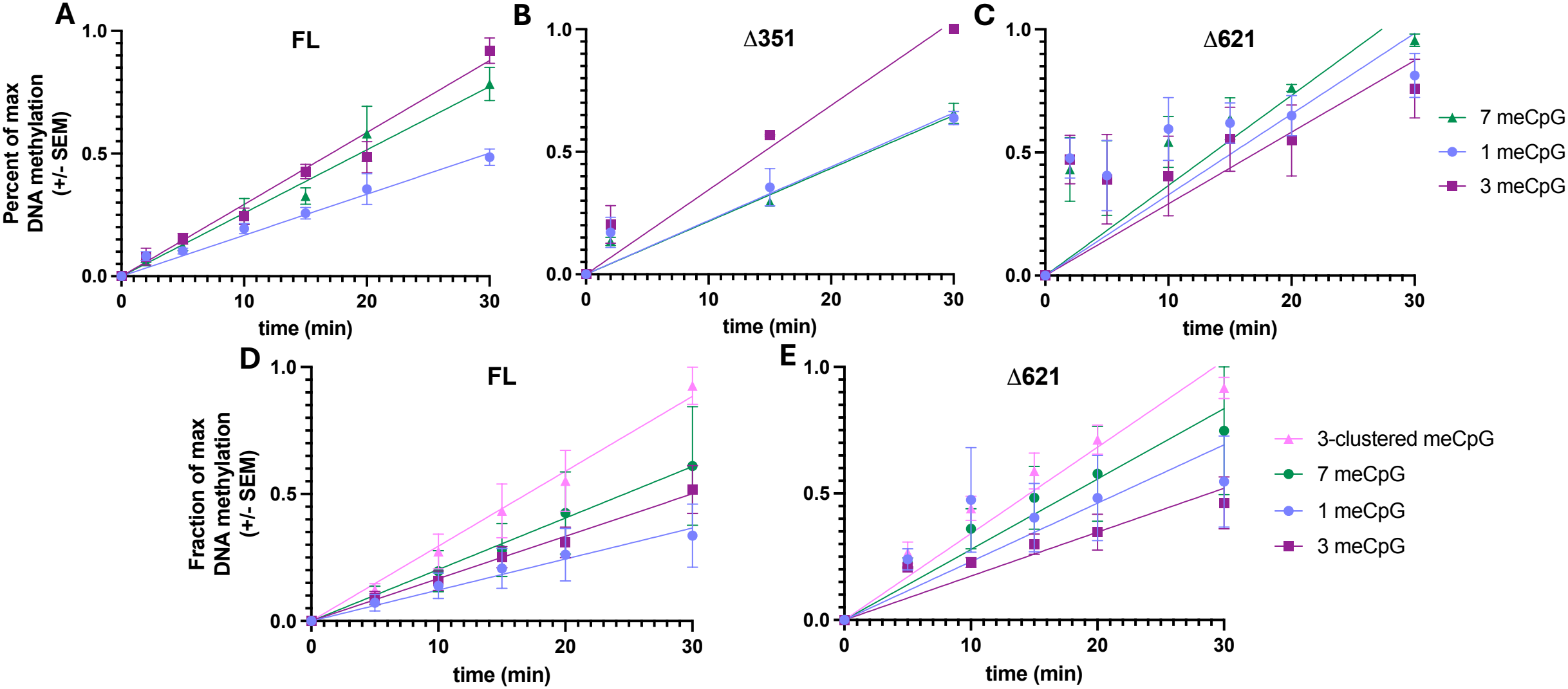
Δ621 truncation has little substrate preference. **A-E**, Results of radioactive methylation activity assay normalized to maximum within each comparison. 250 nM protein was reacted with 2.25 µM DNA. Error bars represent +/- SEM of averaged duplicate reactions (N=6 comparisons of FL with all substrates and Δ621 with all substrates at t=5,10,15,20,30 min). Statistical significance (see below) was calculated with analysis of covariance (ANCOVA). **A**, Comparison of substrate activities for FL DNMT1 (N=12 comparisons at t=5,15,30 min; N=6 comparisons at 5,10,15,20,30 min; N=4 comparisons at 2,15,30 min). Slopes were statistically significantly different (P<0.0001). 3 meCpG vs 7 meCpG compared individually were statistically significantly different (P=0.0192). **B**, Comparison of Δ351 substrate activities (N=4 comparisons at t=5,15,30 min). Slopes were statistically significantly different (P=0.0011), except 1 meCpG vs 3 meCpG slopes were not statistically significantly different (P=0.2592). **C**, Comparison of Δ621 substrate activities (N=6 comparisons at 5,10,15,20,30 min; N=2 comparisons at 2,15,30 min). Slopes were not statistically different (P=0.0932). **D**, Comparison of substrate activities for FL DNMT1. N=6 comparisons with all substrates at t=5,10,15,20,30 min. Slopes were statistically significantly different (P=0.0050). **E**, Comparison of substrate activities for Δ621 truncation. N=6 comparisons with all substrates at t=5,10,15,20,30 min. Slopes were not statistically different (P=0.0859).

The Δ351 truncation exhibited the highest activity on the 3 meCpG substrate and approximately equal activity on the 7 and 1 meCpG substrates (Fig. 5*B*). For the Δ621 truncation, the methylation data were not well fit by a simple linear increase, but nonetheless it was clear that methylation rate of the four DNA substrates was similar (Fig. 5, *C* and *E*). Thus, if the IDR or RFTS makes any contribution to the preference of the enzyme for different substrates, their contribution is less than two-fold.

### Attempts to boost DNMT1 activity

Previous studies have remarked on the slow kinetics of DNMT1 *in vitro* (3-4 orders of magnitude slower than would be needed for stably coupled post-replicative maintenance methylation, considering the speed of the replication fork)(23, 40, 41). Here, we also found DNMT1 activity was slow, with an estimated *k*_*cat*_^*app*^ of 1.4 ± 0.1 h^-1^ for the 7 meCpG substrate under saturating [DNA] conditions (Table 2). This is slower than the reported *in vivo* rate of ∼3 min^-1^.(43) The slow rate we measured for methylation by recombinant human DNMT1 is attributable at least in part to the inclusion of 100 mM KCl in reaction buffers (Fig. S6) and to likely sub-saturating [SAM] (∼650 nM, compared to the previously measured *K*_m_ of ∼3-7 µM(40)).

Ubiquitin-like containing PHD and RING finger domains 1 (UHRF1)(44) and methyl-CpG-binding protein 2 (MeCP2)(24) are bound to DNMT1 in cells and have been shown to boost its activity. We first added full-length MeCp2 to activity assays. Under our reaction conditions, adding MeCP2 did not cause DNMT1 activation but rather inhibition (Fig. S8). To distinguish if this inhibition was at the level of the enzyme or the DNA substrate, we repeated the experiment with a stoichiometric excess of DNA. Activity was restored, indicating that MeCP2 inhibition is likely due to an interaction of MeCP2 with the DNA rather than with DNMT1 (Fig. S8, *A* and *B*). This could mean MeCP2-DNA binding blocks DNMT1 binding or base-flipping activity. Because MeCP2 domains other than the methyl binding domain (MBD) have been shown to interact non-specifically with nucleosome linker DNA(45), we added the isolated MeCP2 MBD to see if it would enhance activity; however, it inhibited the reaction at both low and high DNA concentrations (Fig. S8, *C* and *D*). UHRF1 at equimolar concentration with DNMT1 showed slight inhibition (Fig. S8*E*). Thus, the activation of DNMT1 by UHRF1 and MeCP2 observed *in vivo* are not recapitulated in our simple *in vitro* system, suggesting that additional cofactors, bridging proteins, or post-translational modifications are required for their interaction.

SAH, the depleted methyl donor in the reaction cycle of DNMT1, has been shown to inhibit DNMT1 activity(41, 46). This draws parallels to other SAM-dependent enzymes(47), where SAH depletion in the reaction was important to boost activity into a multi-turnover regime. Consistent with SAH inhibition, SAH hydrolase has been shown to boost DNMT1 activity under certain conditions(48). However, titrating SAH hydrolase in our DNMT1 reaction did not boost activity (Fig. S9). Thus, it does not appear that inhibition of DNMT1 methyltransferase activity by SAH is a substantial factor in our biochemical enzyme assays.

In conclusion, the *in vitro* assay of DNMT1 activity is consistent, reproducible, and responsive to alterations in the DNA substrate and the domain structure of the DNMT1 enzyme, but the rates are substantially slower than those required for maintenance of DNA methylation in living cells.

## Discussion

Our binding results indicate that DNMT1 N-terminal regulatory domains including the IDR, RFTS, and CXXC domains are all important for hemi-methylated DNA binding (Fig. 2*A*). Finding that an IDR enhances DNA binding is unexpected, and it adds to the growing list of proposed functions for this increasingly more appreciated component of the proteome. Structural and biochemical studies support ‘closed’ and ‘open’ DNMT1 conformations(31, 33) mediated by contacts of the RFTS domain with the CAT domain, making the RFTS domain autoinhibitory(32, 34). Increased accessibility of some catalytic domain DNA-binding residues in the Δ621 and Δ729 truncations could explain their tighter DNA binding relative to the Δ351 truncation (Fig. 2*A*), which indicates that the Δ351 truncation is in a ‘closed’ conformation relative to Δ621 and Δ729 because of RFTS:CAT domain contacts(31, 33). The decrease in binding of the Δ621 truncation relative to the FL (Fig. 2*A*) is surprising given the RFTS domain’s previous autoinhibitory characterization(32, 34). If the RFTS functions to block DNA binding residues in the CAT domain, one might expect stronger binding of the Δ621 truncation than FL to DNA. Our results could reflect the loss of some DNA-binding residues in the IDR in combination with exposure of CAT domain DNA-binding residues.

The large positive contribution of the IDR to DNA binding *in vitro* is in contrast to observations in living cells, where mutations in the IDR increased chromatin occupancy by DNMT1(49). This could suggest that the increased chromatin binding of IDR mutants in cells reflects binding to chromatin proteins rather than nucleosome linker DNA. Alternatively, the mutations of negatively charged Asp and Glu amino acids to Ala in the IDR could increase the binding of DNMT1 to DNA.

N-terminal domain contribution to DNA binding (Fig. 2*A*) is also in contrast to the apparent C-terminal binding of (GU)_20_ RNA (Fig. 2*B*), shown to inhibit DNMT1 activity(39). RNA binding to the C-terminus agrees with the recent cryo-EM structure of pUG RNA-DNMT1, which shows RNA binding to the catalytic domain and preventing DNA binding(50). The transcripts of over 1,000 human genes contain pUG-folding competent (GU)_12+_ stretches(51). Given the >10-fold increased affinity for (GU)_20_ RNA compared to hemi-methylated DNA (Fig. 2 and Table 1), local nuclear DNMT1 inhibition and/or kinetic inhibition by RNA in non-dividing cells is plausible. Thus, pUG-fold RNA-induced DNMT1 inhibition in cells merits further investigation. RNA-mediated DNMT1 inhibition may constitute an alternative DNMT1 inhibition strategy pertinent to cancer therapeutics(2, 9–12).

As was predicted given its decreased affinity for hemi-methylated DNA, the Δ621 truncation was less active than FL DNMT1 on a variety of hemi-methylated substrates under sub-saturating [DNA] conditions (Fig. 3). Comparing the truncations under these conditions, Δ621 activity is greater than that of Δ351, which was expected given the weaker DNA binding of Δ351 compared to Δ621 (Fig. 2 and Table 1).

Under saturating DNA conditions, the Δ621 truncation was the most active on the tested substrates (one with a singular hemi-methylated site, and one with 7 hemi-methylated sites) and the differences between FL and Δ351 were collapsed (Fig. 4). This supports the RFTS autoinhibition model previously proposed(32, 34), although our data indicate only ∼2-fold RFTS autoinhibition under these conditions compared to the 600-fold inhibition reported previously(32) (Fig. 4 and Table 2). Because catalytic residues remained intact in the truncations, this argues that DNMT1’s catalytic rate is limited by a conformational change to the active state, which is no longer a barrier for the Δ621 truncation (Figs. 3 and 4).

Our results could be consistent with the RFTS domain, which is deleted in Δ621, having a role in processive methylation. Indeed, previous biochemical characterization of RFTS domain autoinhibition used DNA substrates with one hemi-methylated DNA site (and thus no opportunity for processive methylation)(32, 34). If FL DNMT1 has better processivity, it could methylate faster on a longer substrate with multiple successive hemi-methylated sites compared to the Δ621 truncation (which would be more likely to dissociate and rebind subsequent substrates). Thus, processivity effects could explain the decreased substrate preference of the Δ621 truncation (Fig. 5) and account for the relatively higher activity of FL and Δ351 on substrates with multiple successive sites compared to substrates with only one site (Figs. 3, *B* and *C*, 4*B*, and Table 2).

A potential contribution of the RFTS domain to DNMT1 processivity does not preclude its autoinhibitory regulatory activity in the ‘closed’ conformation (pertinent to the initial DNA binding event). Instead, this could suggest that allosteric activation by the N-terminal IDR binding methylated DNA efficiently relieves autoinhibition. A combination of RFTS deletion increasing catalytic turnover rate and ablating processivity may explain why overexpressing an RFTS deletion construct *in vivo* resulted in both focal hypermethylation and global hypomethylation, rather than the global hypermethylation expected for overexpressing a disinhibited form of DNMT1(52). In addition to facilitating reinterpretation of existing observations, a more complete understanding of the contribution of the RFTS domain to DNMT1-DNA engagement and catalysis could inform future therapeutic strategies targeting RFTS disease mutations(13).

## Experimental procedures

### Protein expression

Baculovirus stocks were generated in Sf9 cells using the Bac-to-Bac system (ThermoFisher, ^41,42^) per manufacturer’s instructions. 1 L of Hi-Five cells at a density of 2 million cells/mL were infected with Baculovirus (MOI: 2-4) expressing a gene for N-terminally maltose binding protein (MBP)-tagged DNMT1 or truncations in ESF 921 expression media (Expression Systems, 96-001-01). Cell cultures were incubated for 68 hours at 27°C, shaking at 130 rpm. Cells were harvested by centrifugation for 20 min at 2500 rpm (JA-9 rotor, Beckman) at 4°C. Cell pellets were flash frozen in liquid nitrogen and stored at -80°C until needed for protein purification.

### Protein purification

Hi-Five cell pellets expressing full-length DNMT1 or truncations thereof were weighed, and 6 g was gently resuspended on ice in 50 mL lysis buffer (10 mM Tris HCl pH 7.5, 250 mM NaCl, 0.5% NP-40, 1 mM TCEP, 1x protease inhibitor cocktail [Sigma-Aldrich, P8340-1ML]). Pellet was rotated at 4°C for 20 min. Lysed cells were then centrifuged at 15,000 rpm for 30 min at 4°C (JA-20, Beckman). The supernatant was then rotated with pre-equilibrated 1 mL amylose resin/g cell pellet (NEB, E8021L) for 120 min at 4°C. The amylose-bound sample was then washed with 10 column volumes (cv) lysis buffer, then 16 cv high salt wash buffer (10 mM Tris-HCl pH 7.5, 500 mM NaCl, 1 mM TCEP), and finally 16 cv low salt wash buffer (10 mM Tris-HCl pH 7.5, 150 mM NaCl, 1 mM TCEP). Sample was centrifuged at 1,000 rcf for 5 min between washes. The MBP-tagged protein was then eluted with low salt wash buffer containing 10 mM maltose. The eluate was then concentrated using 30 kDa MWCO concentrator tubes (Millipore, UFC9030). To cleave MBP tag, eluate was incubated overnight with 1:50 w/w ratio PreScission Protease:MBP-DNMT1 at 4°C. Proteins were then purified by ion-exchange chromatography over a HiTrap 5 mL Heparin HP column (Cytiva, 17-0407-03). Eluted proteins were then further purified and brought into low salt wash buffer using size-exclusion chromatography over a Superose 6 Increase 10/300 GL column (Cytiva, 29-0915-96). Purified protein fractions were pooled, concentrated, and aliquoted. 10 µL 10 µM aliquots were flash-frozen in liquid nitrogen and stored at -80°C. Any unused protein was discarded after an aliquot was thawed.

### Electrophoretic mobility gel shift assay

RNA/DNA oligos were synthesized by IDT and ^32^P end labeled accordingly: 50 pmol of nucleic acid was incubated with 10 units T4 PNK (NEB, M0236S), 1 µL γ-^32^P-ATP (Revvity, BLU002250UC), and 1X PNK buffer for 30 min at 37°C. Radiolabeled RNAs were purified using Sephadex G-50 resin and measured by scintillation counting. Labeled RNA oligos were heated to 95°C for 5 min in refolding buffer (50 mM Tris-HCl pH 7.5, 100 mM KCl, 2.5 mM MgCl_2_, 0.1 mM ZnCl_2_, 2.0 mM 2-mercaptoethanol, 5% v/v glycerol) and snap cooled on ice for 2 min, then incubated for 30 min at 37°C. Labeled DNA oligos were resuspended in refolding buffer without heating/cooling steps. Binding reactions were done in triplicate with 2-fold dilutions of DNMT1/truncations (starting at 4 µM and ending at 1.9 nM). Protein was incubated with 1000 cpm of end-labeled nucleic acid in binding buffer (50 mM Tris-HCl pH 7.5, 100 mM KCl, 2.5 mM MgCl_2_, 0.1 mM ZnCl_2_, 2.0 mM BME, 0.05% NP40, 5% v/v glycerol, 0.1 mg/mL BSA [NEB, AM2614], 0.1 mg/mL baker’s yeast tRNA [Sigma, R5636]). Binding reactions were incubated for 1 hour at 26°C. Reactions were run on a 1% agarose 1X TBE gel for 90 min at 66 V in a 4°C cold room. Gels were then dried and exposed overnight and imaged using an Amersham Typhoon 5 scanner (Cytiva, 29187191). Gel shifts were quantified using GelAnalyzer 19.1 and binding curves were generated with Prism 10.

### Methylation activity assay

Enzyme activity assays were performed as previously described(40, 41). In brief, ^3^H-methyl incorporation into hemi-methylated DNA substrates was measured by scintillation counting after reaction with DNMT1 and truncations at various timepoints. 250 nM DNMT1 was reacted with 2.25 µM or 22.5 µM hemi-methylated DNA duplex and 2.8 µCi ^3^H-SAM which corresponded to approximately 650 nM (Revvity, NET155V250UC) in 1X binding buffer (50 mM Tris-HCl pH 7.5, 100 mM KCl, 2.5 mM MgCl_2_, 0.1 mM ZnCl_2_, 2.0 mM BME, 0.05% NP40, 5% v/v glycerol, 0.1 mg/mL BSA [NEB, AM2614], 0.1 mg/mL baker’s yeast tRNA [Sigma, R5636]). Reactions were done in duplicate and incubated for indicated time at 37°C.

(Thus, duplicate reactions with N = 2 experiments corresponds to 4 measurements.) Reactions were quenched with 10 mM cold SAM (NEB, B9003S) and placed on ice. Reactions were blotted on 2cm^2^ Hybond XL membrane (Cytiva, RPN203S) and washed 3X with 8 mL/reaction potassium phosphate buffer (50 mM potassium phosphate, monobasic) followed by 1 wash in 8 mL/reaction 80% ethanol and 1 wash in 8 mL/reaction 100% ethanol. Activity was measured by liquid scintillation counting. Background was subtracted based on blank reaction containing no protein. Although this method sensitively measures methylation levels, we could not convert counts per minute (cpm) to absolute moles of methylated product because the efficiency of the liquid scintillation counting could not be determined. Scintillation counting efficiency was measured to be 58% when pipetting source ^3^H-SAM into vials and was decreased to 10% when blotting ^3^H-SAM on nylon and then counting. These estimates are not directly applicable to the DNMT1 reaction because the incorporation of the ^3^H-methyl into DNA would further quench scintillation to an unknown extent.

## Data availability

All processed data supporting the findings of this study are contained within the article and supporting information. Raw liquid scintillation counter outputs (cpm measurements) and uncropped replicate gel images used to generate binding curves are available upon request from Ella Tommer, University of Colorado Boulder.

## Supporting information

This article contains supporting information.

## Acknowledgements

We would like to thank Liqi Yao and Jess Song from the Vignesh Kasinath lab for their gifts of purified MeCP2 and UHRF1 proteins, respectively. We thank Vignesh Kasinath, Jess Song, Eliza Lee, Wayne Hemphill, Anne Gooding and Johannes Rudolph for helpful conversations regarding this work.

## Funding and additional information

E.R.T. was supported by the Interdisciplinary Predoctoral Training in Molecular Biophysics NIH T32GM145437. T.R.C. is an investigator of the Howard Hughes Medical Institute.

