## Supporting information for "The contribution of human DNMT1 N-terminal regulatory domains to DNA binding and catalysis"


**Supporting information for submission to Journal of Biological Chemistry (JBC)**

### SUPPORTING INFORMATION

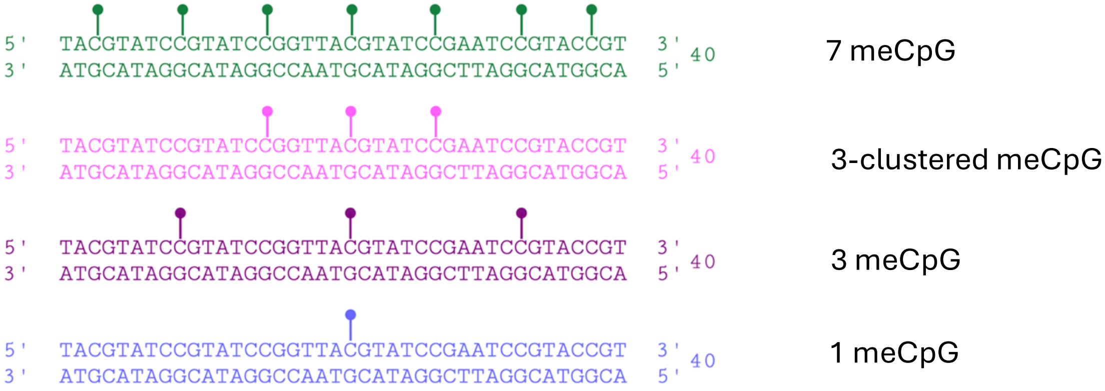


**S1: Full representation of substrates used in activity assays.** 5-methyl-cytosine is represented as a ball and stick. Oligo names are noted on the right.

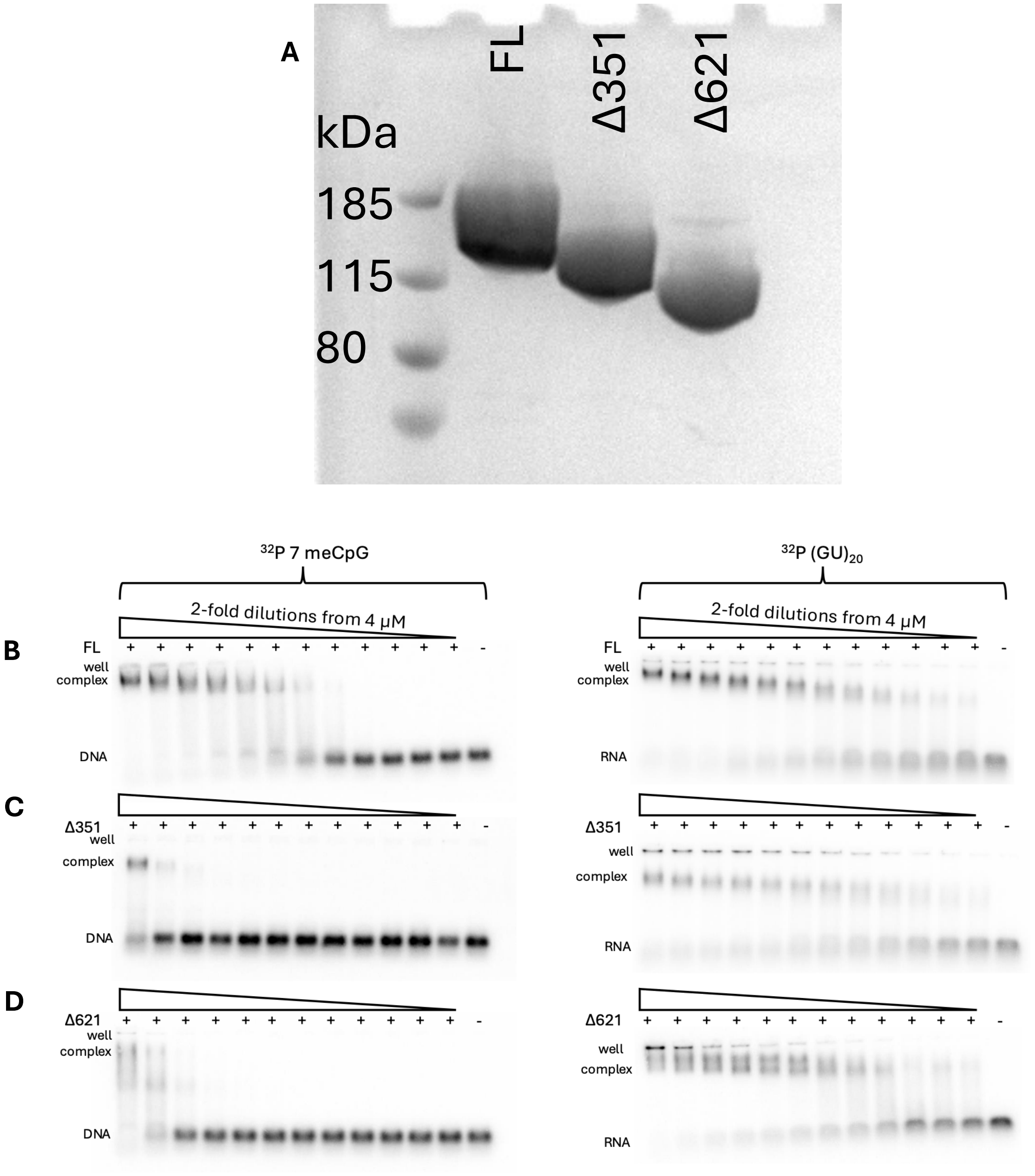


**<u>S2:</u> Purity of truncated DNMT1 protein preparations and representative DNA and RNA binding experiments**. A, 4-12% bis-tris acrylamide denaturing gel showing FL (lane 1, 183 kDa) Δ 351 (lane 2, 143 kDa) and Δ621 (lane 3, 100 kDa). 10 μL of 10 μM protein in low salt wash buffer (100 mM NaCl, Tris-HCl pH 7.5) with 1X LDS buffer (Invitrogen, NP0008) was boiled at 95°C for 5 min before loading on pre-cast gel (Invitrogen, NP0321BOX). Gel was run at 50 mA for 1 hour in MOPS SDS running buffer (Invitrogen, NP0001) before visualization with Coomassie Instant Blue (Abcam, ab119211). B-C, Representative EMSAs quantified in *figure 2*. The leftmost lane of each gel contains 4 μM DNMT1 and trace $^{32}$P end labelled 7 meCpG DNA (left gels) or $^{32}$P end labelled (GU)$_{20}$ RNA (right gels). Each subsequent lane represents a two-fold DNMT1 dilution. The last lane contained no protein. Fraction bound was quantified by dividing the intensity of the bound fraction (top band excluding well shift and smear if present) by the intensity of the entire lane (excluding well shift if present). B, representative EMSA gels with FL DNMT1 binding to DNA (left) and RNA (right). C, representative EMSA gels with Δ351 truncation binding to DNA (left) and RNA (right). D, representative EMSA gels with Δ621 truncation binding to DNA (left) and RNA (right).

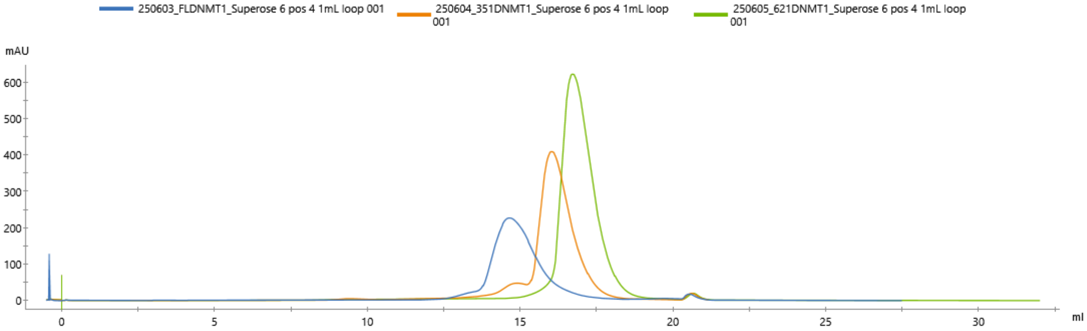


**<u>S3:</u> DNMT1 and truncations elute as discrete populations from size exclusion chromatography (SEC).** Representative SEC traces showing absorbance at 280 nm for FL (blue), Δ351 (orange), and Δ621 (green) resolved on a Superose 6 Increase 10/300 GL column equilibrated in low salt wash buffer. Each construct elutes as a single, symmetric peak, consistent with a discrete, homogeneous species. Fractions including the small left shoulder seen in the FL and Δ351 trace were not collected to avoid retention of aggregates or higher order oligomers. Elution volumes shift in the expected direction with decreasing molecular weight.

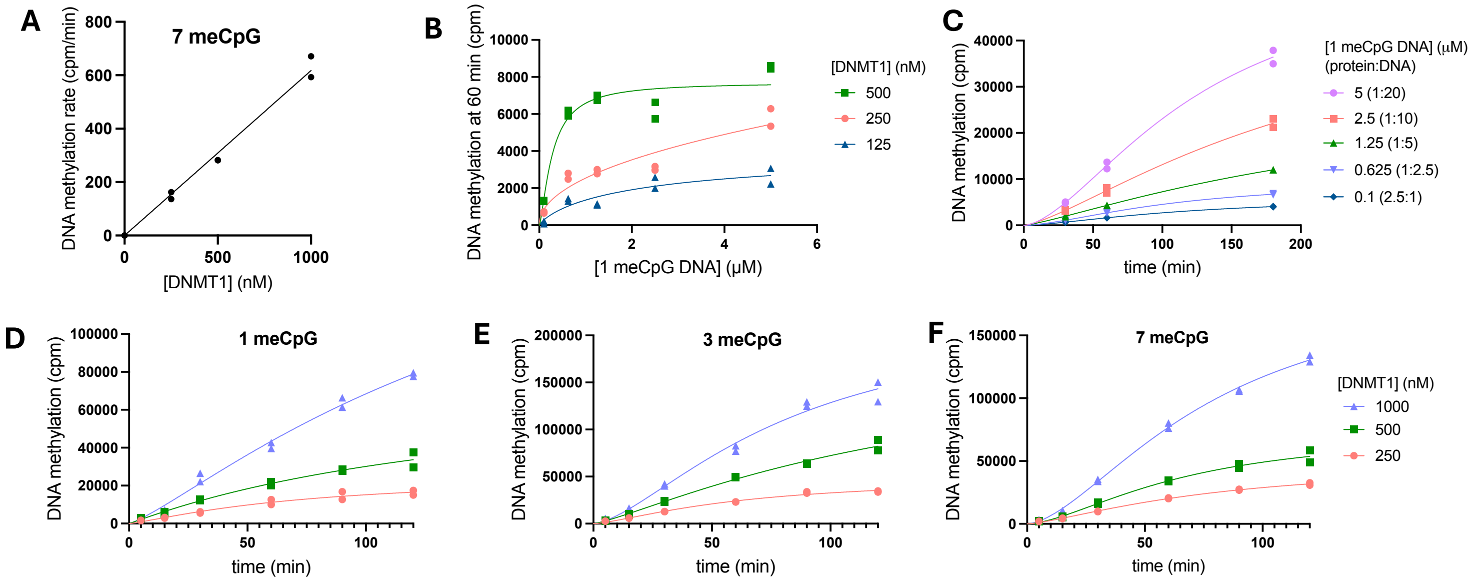


**<u>S4:</u> Reaction rates depend on [DNMT1] and on [DNA] across various hemi-methylated substrates**. A-C, Results of radioactive methylation assay with FL DNMT1. A, DNA methylation rate in counts incorporated/min at varied [FL DNMT]. B, $^3H$-methyl incorporation at 60 min with varied [FL DNMT1] and varied [1 meCpG DNA]. C, $^3H$-methyl incorporation as a function of time with 250 nM FL DNMT1 and varied [1 meCpG DNA]. FL DNMT1 was titrated and reacted with 2.25 µM 1 meCpG (D), 3 meCpG (E), and 7 meCpG (F) DNA.

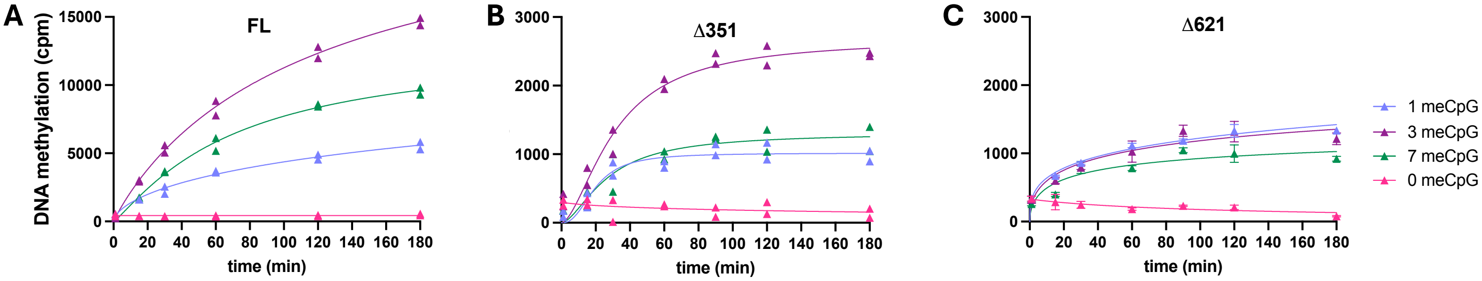


**S5: FL and N-terminal truncations are not active on unmethylated DNA.** A-C, Results of radioactive methylation activity assay with various substrates (*figure S1*) as well as completely unmethylated 0 meCpG substrate. 250 nM protein was reacted with 2.25 μM DNA. A, Activity of FL DNMT1 with y-axis scaled from 0-15000 cpm. B, Activity of Δ351 truncation with y-axis scaled from 0-3000 cpm. C, Activity of Δ621 truncation with y-axis scaled from 0-3000 cpm.

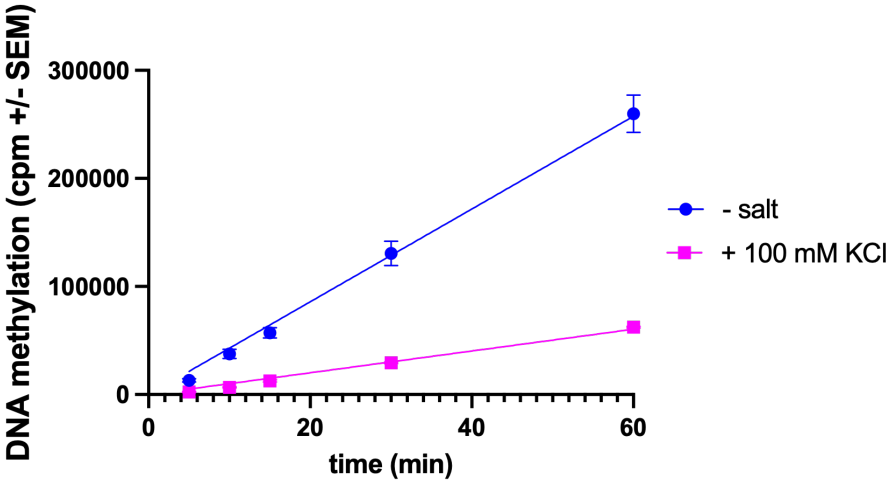


**<u>S6:</u> 100 mM KCl in DNMT1 *in vitro* reaction buffer decreases activity ~5-fold**. Activity assays with FL DNMT1 +/- 100 mM KCl in buffer. 250 nM FL DNMT1 was reacted with 11.25 μM 1 meCpG substrate. Buffer components were as described in methods, except for 100 mM KCl omitted from the -salt condition. Error bars represent +/- SEM of N = 3 reactions each done in duplicate. Reactions were statistically different (P = 0.0184, Welch’s T-test).

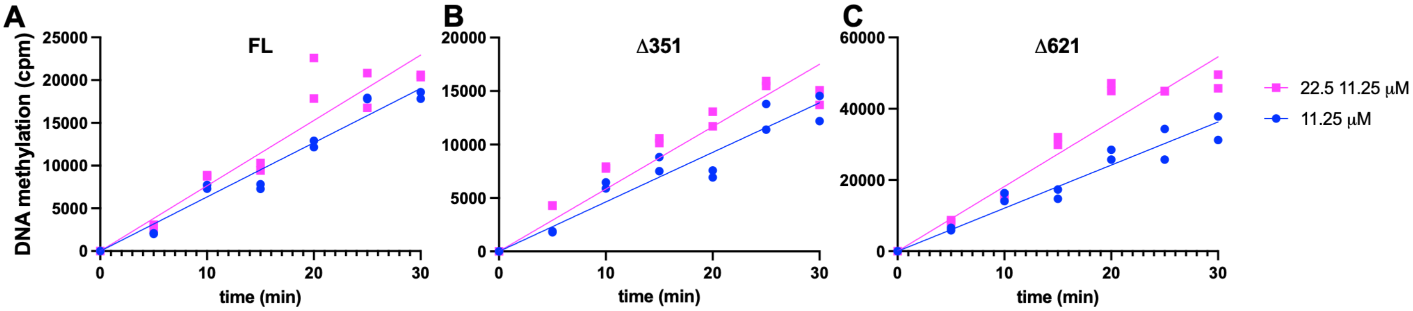


**<u>S7:</u> 11.25 μM and 22.5 μM DNA are approaching saturation for FL DNMT1 and N-terminal truncations**. A-C, 250 nM FL DNMT1 (A) or N-terminal truncation (Δ351 in B and Δ621 in C) was reacted with 11.25 or 22.5 μM 1 meCpG DNA. Rates were similar, indicating that 11.25 μM DNA was approaching saturation for all three enzymes. To guarantee saturation, 22.5 μM DNA was chosen for saturating [DNA] experiments in *figure 4*.

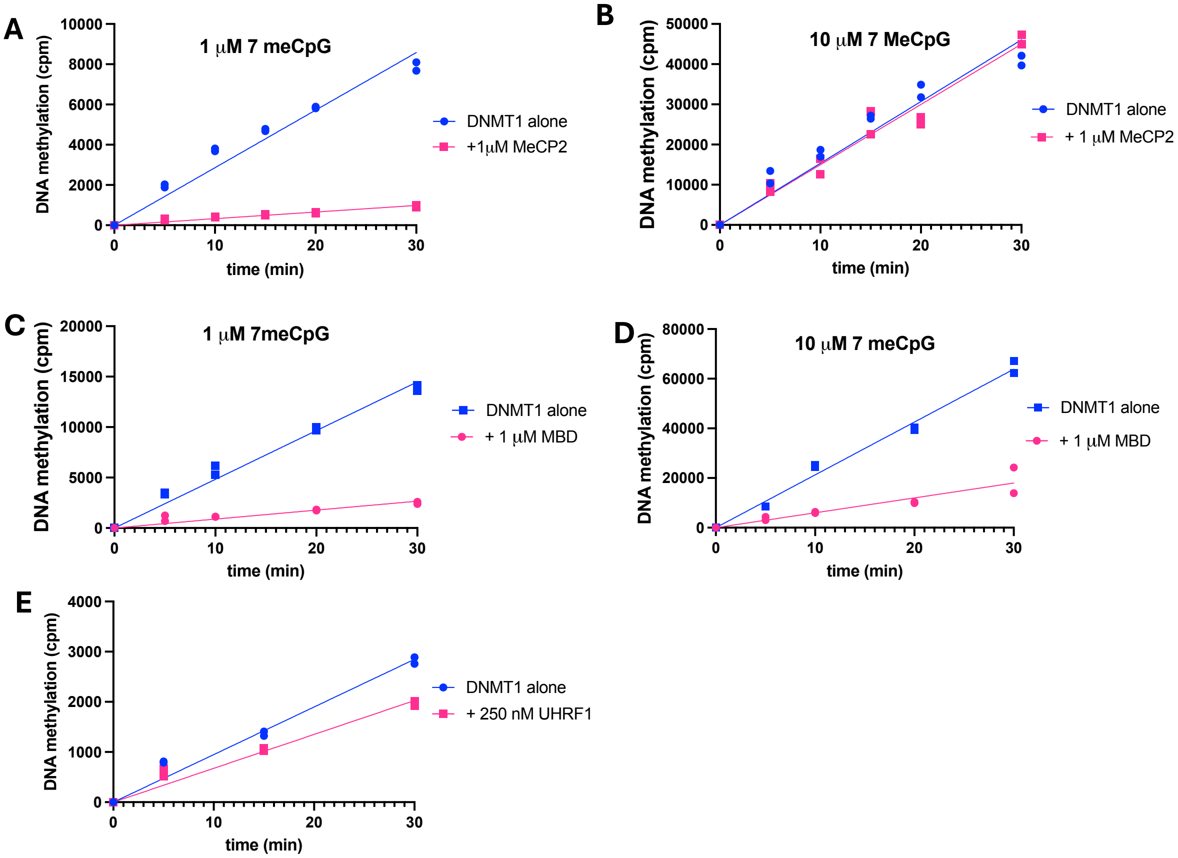


**S8: Interacting proteins do not boost DNMT1 activity.** Activity assays with the addition of interacting proteins reported to be DNMT1 activators. A-E, 250 nM FL DNMT1 was reacted with various interacting proteins. Data points represent duplicate reactions. A, Inhibition when FL DNMT1 was reacted with 1 μM full-length MeCP2 protein and 1 μM 7 meCpG substrate. B, No inhibition when FL DNMT1 was reacted with 1 μM full-length MeCP2 protein and 10 μM 7 meCpG substrate. C, Inhibition when FL DNMT1 was reacted with 1 μM MeCP2 MBD domain and 1 μM 7 meCpG substrate. D, Inhibition when FL DNMT1 was reacted with 1 μM MeCP2 MBD domain and 10 μM 7 meCpG substrate. E, Slight inhibition when FL DNMT1 was reacted with 250 nM UHRF1 and 2.25 μM 7 meCpG substrate.

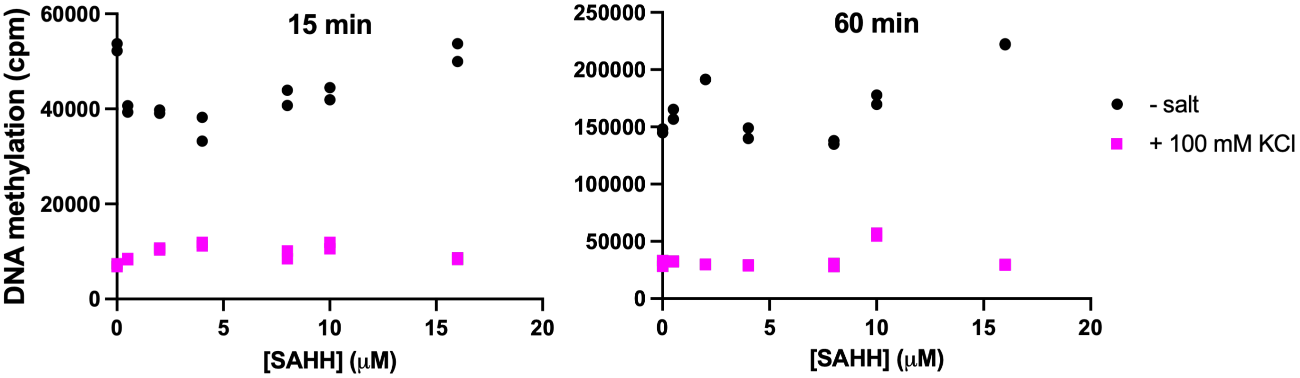


**<u>S9:</u> SAH hydrolase does not boost DNMT1 activity.** Activity assays with FL DNMT1 with a titration of SAH hydrolase enzyme to quench product inhibition by accumulation of SAH (depleted methyl donor) as DNMT1 reaction proceeded. Buffer components were as described in methods with the addition of 50 nM NAD+ as a cofactor for SAH hydrolase and 100 mM KCl omitted from the -salt condition. SAH hydrolase was titrated from 0 µM to 16 µM in 2-fold dilutions. Activity was measured at 15 minutes and 60 minutes with each reaction done in duplicate. For titrations, volume was accommodated with SAH hydrolase storage buffer (20% glycerol, 50 mM Tris HCl pH 7.5, 1 mM 2-mercaptoethanol, 1 mM NAD+).
